# AI Driven Quality Control: Siamese ConvNeXt-Based Deep Learning Model for Block-Slide Tissue Section Completeness in Histopathology

**DOI:** 10.64898/2026.12.23.773798

**Authors:** Shang Wei Song, Yan Li, Jabed Iqbal, Li Yan Khor, Cui-Li Yan, David Jia Jun Chong, Luke Shiun Hurng Lo, Jing Yang Tham, Lee Hong Song, Clara Chan, Seow Ye Heng, Hui Min Chua, Chee Leong Cheng

## Abstract

**Background:** Real-time quality control of block-to-slide tissue completeness represents a significant bottleneck in histopathology workflows. Manual verification is time-intensive, vulnerable to human error, and creates workflow inefficiencies.

**Methods:** We developed a Siamese ConvNeXt-Based Deep Learning Model to compare block and slide image pairs for completeness assessment. The primary dataset consisted of 430 labelled pairs collected prospectively over 10 weeks at Singapore General Hospital, with an additional 550 pairs from previous study forming a combined dataset of 980 pairs.

**Results:** On the held-out test set (n=198), the best of our trained model achieved ROC-AUC of 0.916 (95% CI, 0.866 - 0.954) with a sensitivity of 0.925 and precision of 0.864. Error analysis identified two main challenges: tissue appearance mismatch between the block and corresponding slide (n=10), and low colour contrast between the tissue and the block cassette (n=5).

**Conclusions:** The proposed AI-driven quality control system demonstrates promising performance for automating tissue completeness assessment in histopathology laboratories. These findings support further evaluation of automated block–slide quality control as part of routine laboratory workflows. Future work should include prospective clinical evaluation and multicentre validation. Additional assessment of quality parameters including tissue folding, staining quality, and air bubble detection could be explored.

## 1. Introduction and Background

Artificial intelligence (AI) has made significant advances in digital pathology, with deep learning models and, more recently, medical and pathology foundation models demonstrating high diagnostic accuracy across a wide range of histopathological tasks^1–4^. Beyond diagnostics applications, AI has also been applied to quality control tasks, such as the detection of artifacts and image quality issues in whole-slide images (WSI)^5^. These approaches primarily focus on assessing the quality of the slide images after the tissue has been successfully transferred and scanned. However, comparatively little research has investigated on utilising AI for quality control at an earlier stage of the histopathology workflow.

In routine histopathology practice, quality control begins long before whole-slide image acquisition^6,7^. Following tissue sectioning and staining, histotechnologists conduct a visual inspection on the formalin-fixed paraffin-embedded (FFPE) tissue block with the corresponding glass slide. The quality control checks include confirmation of correct block-slide pairing, verification of complete tissue transfer, identification of air bubbles and tissue folds, assessment of staining quality and evaluation of overall section quality^8,9^. These inspections are essential to ensure specimen quality before pathological assessment. In particular, microtomy and slide preparation has been identified as source error that could contribute to diagnostic quality and patient care^10–12^. Currently, the inspections are performed manually, they are time-consuming, susceptible to human error, and subject to inter-observer variability^13^, creating workflow bottlenecks in high-volume laboratories. For example, the Histopathology Laboratory at Singapore General Hospital (SGH) processes approximately 225,423 FFPE blocks and 434,150 stained slides annually, illustrating the scale at which quality control is routinely performed. These challenges are further exacerbated by rising diagnostic workloads, with pathology requests estimated to increase by 5-10% annually, alongside persistent workforce shortages, placing additional pressure on already resource-constrained histopathology services^14^.

Recent studies have explored the use of digital imaging systems within histopathology quality control workflows. Among these, BlocDoc (SPOT Imaging, Sterling Heights, USA) was developed to capture paired images of tissue blocks and corresponding glass slides during routine processing^9^. While the system enhances image visualisation and enables digital documentation of the tissue preparation workflow, quality assessment remains a manual process over digitalised images. Separately, Singh *et al*. proposed a proof-of-concept approach for automated histopathology quality control by comparing the tissue area of paired block and slide images using conventional image analysis techniques^15^. Although this demonstrated the feasibility of digital image analysis for quality control, the method relied primarily on handcrafted area-based measurements limiting assessment of more complex tissue characteristics such as fragmented specimens or irregular tissue morphology.

In this study, we extend the digital imaging workflow by integrating a Siamese neural network for automated block-slide completeness assessment. Tissue completeness was selected as the main quality control task because incomplete tissue transfer represents a major source of slide recuts, accounting for as much as 30% of repeat sectioning requests^16^. During the preparation of this work, Tang *et al*. independently reported an AI framework for automated histopathology quality control that focused on verifying FFPE block and slide consistency^17^. Although both studies employed a Siamese architecture with a ConvNeXt-Tiny backbone for AI-assisted histopathology quality control, they address different quality control tasks. Tang *et al*. evaluated whether a glass slide was matched to the correct FFPE tissue block, i.e., whether the block and slide belonged to the same specimen. Their negative examples were created by deliberately pairing blocks with slides from different specimens. In contrast, the present study only used correctly matched block-slide pairs from the same specimen to determine whether all relevant tissue in the block had been transferred onto the corresponding glass slide after sectioning. Together, these approaches could contribute to a more comprehensive assessment of block-slide quality in routine histopathology workflows.

## 2. Methods

### 2.1 Study Design

This study was conducted at the Singapore General Hospital Histopathology Laboratory using block-slide pairs collected from routine clinical practice. The study utilised a combination of retrospectively retrieved cases and prospective collected cases. The prospective data collection was conducted over a 10-week period from 14 April to 19 June 2025 where the block-slide pairs were systematically collected and documented four days per week. Out of the 442 collected block-slide pairs, 430 unique block-slide pairs were retained into the final dataset. The study was determined to be exempt from Institutional Review Board (IRB) review by the SingHealth Centralised IRB and Ngee Ann Polytechnic IRB.

### 2.2 Dataset

#### 2.2.1 Dataset Description and Image acquisition

The final dataset comprised 980 block-slide pairs, of which 382 were complete, 598 were incomplete. The dataset represented a diverse range of tissue types (n=72) including breast, colon, skin, lung, thyroid, lymph nodes, and other specimens (**Figure 1a, 1b**). The block-slide images were acquired using the BlocDoc Image Capturing Device under standardised lighting conditions to ensure consistent image quality. Block-slide images were acquired using two imaging modalities: BlocDoc polarised imaging (n=490), BlocDoc reflective imaging (n=490), to capture different tissue characteristics.

**Figure 1.**
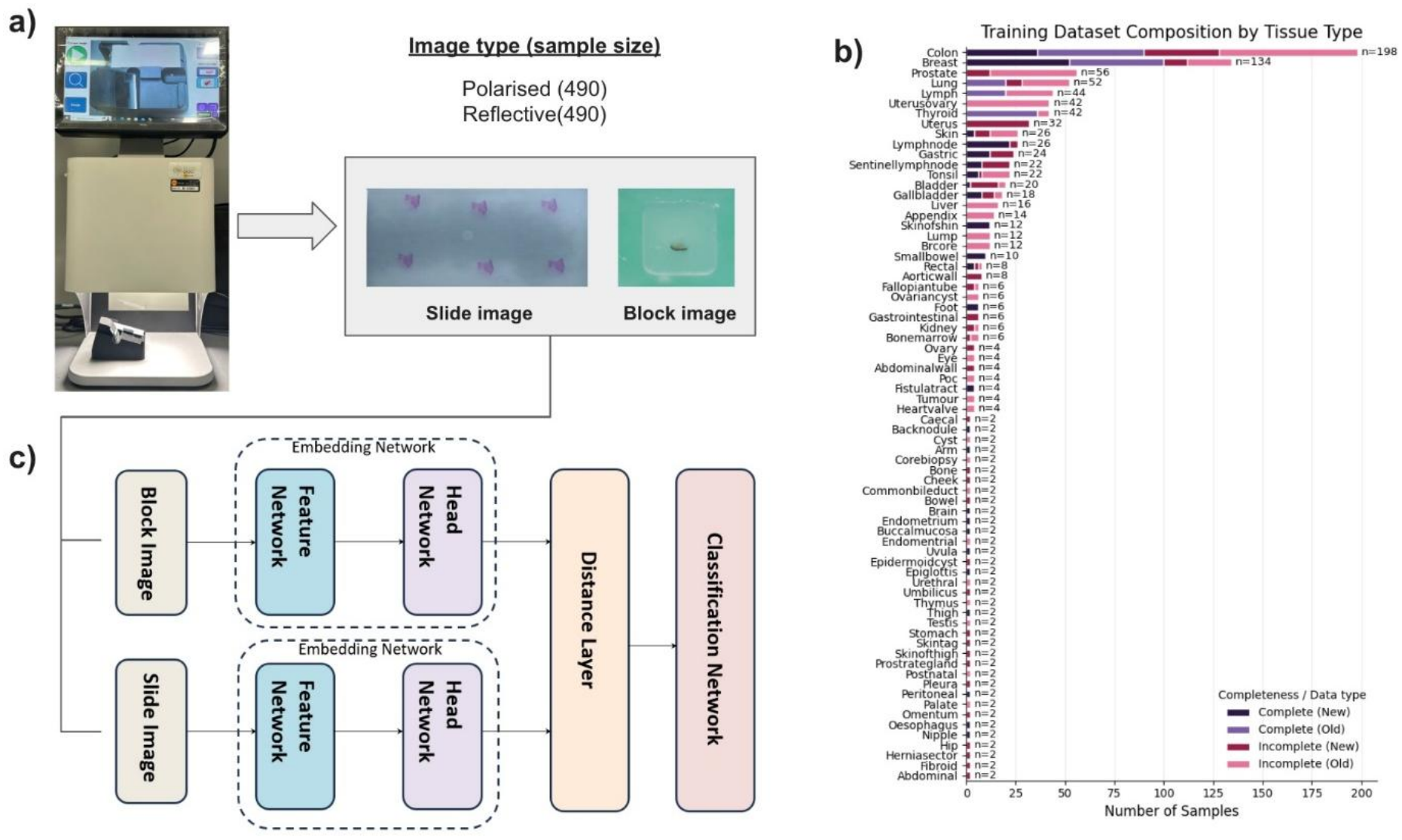
Data Acquisition and Model Schematic. a) Illustration of data acquisition with different image modalities. b) Bar chart of dataset’s tissue type composition c) Siamese based Model Architecture for Block-Slide Quality Check

#### 2.2.2 Ground Truth Annotations

For the prospective data collection, incomplete block–slide pairs were collected by imaging cases that were rejected by histotechnologists due to incomplete tissue transfer during the routine workflow. Incomplete tissue transfer is defined as partially present or missing tissue areas and/or fragmented specimens on the glass slide. Complete block–slide pairs were defined as those accepted during routine processing and subsequently passed to the pathologist for assessment. The retrospective dataset was annotated by JYT using the same criteria in a previous study.

### 2.3 Dataset Preparation

#### 2.3.1 Dataset Partitioning

Data splitting was performed at tissue-block level to prevent data leakage, such that all images from the same tissue block were assigned to a single data partition. The dataset was first divided into training (80%) and test (20%) sets, after which 10% of the training set was allocated to the validation set. Splits were stratified by tissue type and completeness label to maintain a similar distribution of tissue types and class labels across the training, validation, and test sets.

Due to the limited dataset size, there were some tissue types with fewer than three samples. Those tissue-types were manually assigned to the training set. The number of manually assigned cases was deducted from the target training-set size to preserve the intended overall split proportions. Because individual tissue blocks could contribute multiple block–slide pairs, exact target proportions could not always be achieved while maintaining block-level grouping. The remaining cases were then stratified by tissue type and completeness label and assigned to the training, validation, and test sets as closely as possible to the predefined split ratios. The detailed distribution of complete and incomplete block-slide pairs across the training, validation, and test sets is presented in **Table 1**

**Table 1.** Detail breakdown of training, validation and test set.

| **Data Split** | **Total Pairs** | **Complete** | **Incomplete** | **Completeness Ratio** |
|---|---|---|---|---|
| Training | 684 | 266 | 418 | 0.389 |
| Validation | 98 | 38 | 60 | 0.388 |
| Test | 198 | 78 | 120 | 0.394 |
| Total | 980 | 382 | 598 | 0.393 |

#### 2.3.2 Image Preprocessing

All images underwent a standardised preprocessing pipeline prior to model training. Images resized to 224×224 pixels to match the input requirements of most convolutional neural network (CNN) input requirements. Images were verified to be in RGB colour space, and pixel values were normalised to the [0, 1] range. No stain normalisation was applied.

### 2.4 Model Architecture and Development

#### 2.4.1 Architecture of Model

The proposed model uses a Siamese neural network architecture to assess the completeness of tissue block–slide pairs (**Figure 1c**). The network consists of two weight-sharing branches that independently process the tissue block and corresponding slide images. Each branch contains a feature extraction backbone followed by a multi-layer perceptron (MLP) projection head to generate fixed-length embedding vectors for comparison and classification.

Several CNN backbones were evaluated as feature extractors, including VGG16, ResNet50, EfficientNet-V2-S, and ConvNeXt. Based on comparative performance (supplementary material), ConvNeXt-Tiny was selected as the backbone for the final model.

#### 2.4.2 Model training strategy

##### 2.4.2.1 Data Augmentation

To improve model generalisation and prevent overfitting, data augmentation was applied exclusively to the block and slide images in the training set. The augmentation strategy included random rotation, horizontal flipping, random brightness adjustments, Gaussian noise, random cropping, colour jitter and random, affine shear transformation. No data augmentation was applied to validation and the test set.

##### 2.4.2.2 Training protocol

The model was optimised using binary cross-entropy loss. Model parameters were updated using the AdamW optimiser. A ReduceLROnPlateau learning rate scheduler was applied.

Transfer learning was performed using ImageNet-pretrained backbones. During the initial training phase, the feature extraction backbone was frozen while the projection and classification heads were trained. The backbone was then gradually unfrozen for fine-tuning with a reduced learning rate.

Models were trained with early stopping based on validation loss. To ensure reproducibility, all experiments were performed using a fixed random seed. The seed was applied to all relevant libraries, including Python, NumPy, and PyTorch.

### 2.5 Model evaluation

Model performance was evaluated on the independent test set using standard classification metrics, including accuracy, precision, recall (sensitivity), F1-score and the area under the receiver operating characteristic curve (ROC-AUC). Since the main objective is to flag and identify incomplete block-slide pairs for manual review, the incomplete block-slide pairs were defined as the positive class. To quantify uncertainty in performance estimates from the independent test set (n = 198), 95% confidence intervals were estimated using non-parametric bootstrapping. The test set was resampled with replacement to its original size over 2,000 iterations, and performance metrics were recomputed for each bootstrap sample. Bootstrap samples containing only a single class were excluded from ROC-AUC estimation, as ROC-AUC will be undefined. Confidence intervals for ROC-AUC, accuracy, sensitivity, precision, and F1-score were defined by the 2.5th and 97.5th percentiles of their respective bootstrap distributions. Threshold-dependent metrics were calculated using a fixed probability threshold of 0.5. Analyses were performed in Python using NumPy and scikit-learn.

In addition, a systematic visual review of misclassified block–slide pairs were performed to identify recurring error patterns and potentially ambiguous ground-truth annotations.

### 2.6 Implementation Details

The proposed model was initially implemented using TensorFlow/Keras on CPU, but migration to PyTorch was implemented. Training was performed on an HP RTX A4000 GPU with 8GB VRAM. The PyTorch implementation completed processing of 684 pairs in less than four hours compared to TensorFlow’s 12 hours, representing a threefold improvement in computational efficiency, resulting in significant performance improvements and reduced training time.

## 3. Results

### 3.1 Performance of Proposed Model

The proposed model achieved an ROC-AUC of 0.916 (95% CI, 0.866 - 0.954) (**Figure 2a**). The confusion matrix (**Figure 2b**) summarizes the classification outcomes at the selected decision threshold. The model achieved a sensitivity of 0.925 (95% CI, 0.875 - 0.968), indicating that most incomplete pairs were correctly identified. Precision was lower at 0.864 (95% CI, 0.801 - 0.915), reflecting a greater proportion of false-positive predictions among cases classified as incomplete (**Figure 2c**). Representative examples of correctly classified complete and incomplete block-slide pairs are shown in Figure 2D. The average inference time of 170 ms per block-slide pair on a HP RTX A4000 GPU with 8GB VRAM, demonstrated that model inference could be performed with minimal computational delay.

**Figure 2.**
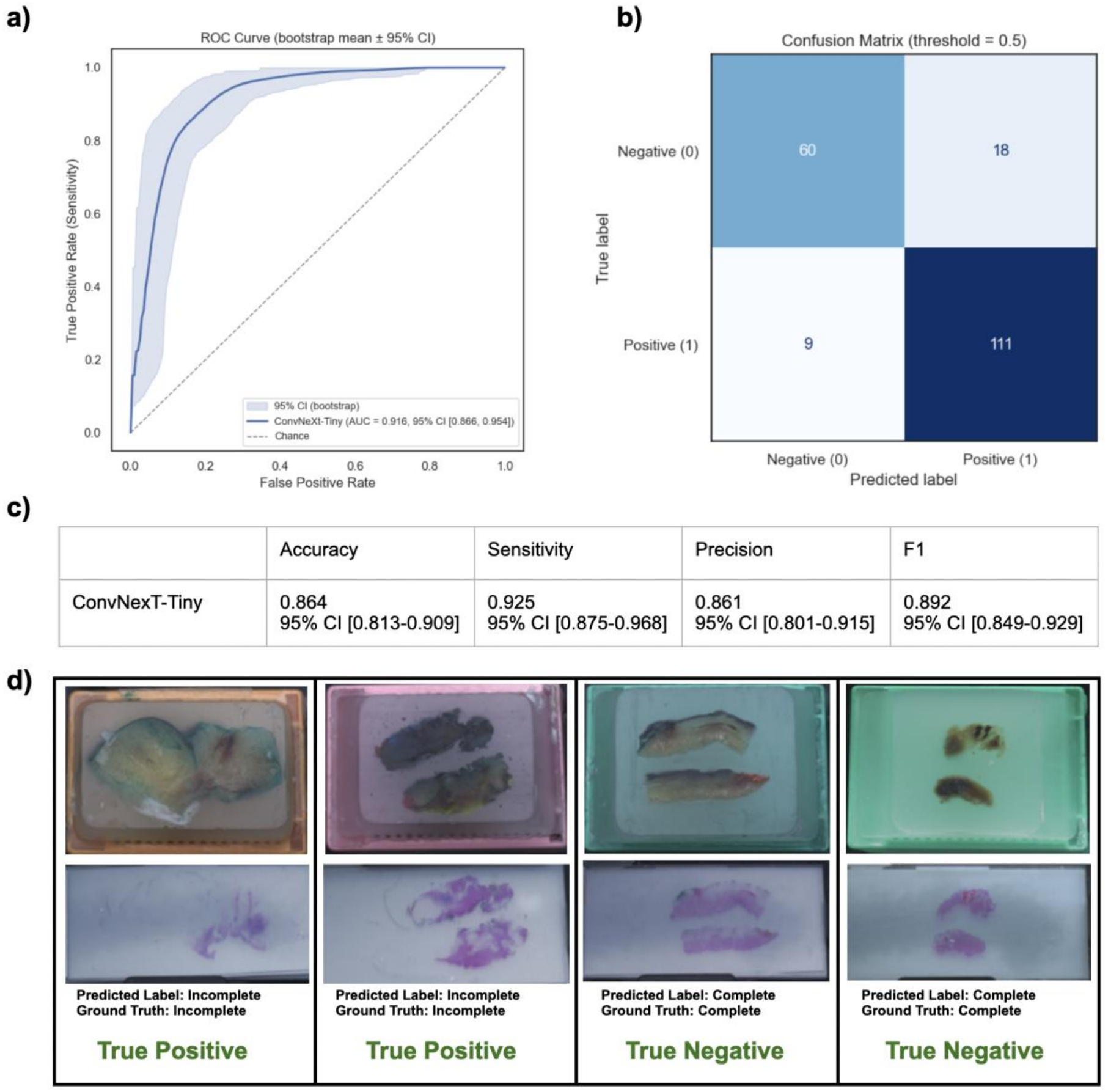
Performance evaluation of the model. a) Receiver operating characteristic, ROC-AUC curve. b) Confusion Matrix. c) Evaluation metrics of the proposed model, d) Examples of correct predictions.

### 3.2 Error analysis of the Model

To better understand the model failure modes, error analysis was performed on all 27 misclassified block-slide pairs (18 false positives and 9 false negatives). Visual review of misclassified cases identified two recurring patterns. First, tissue appearance mismatch between the block and corresponding slide was observed in seven false-positive and three false-negative cases. Notably, lymphoid related tissue (Lymph, LymphNode, SentinelLymphNode tissue types) accounted for 9 of the 18 false positives (**Supplementary material, Table S1**) with 6 out of the 9 cases presenting this observed pattern. Second, low colour contrast between the tissue and the block cassette was observed in several misclassified cases (n=5). Some misclassified pairs showed no apparent visual features that could readily explain the model prediction.

Representative examples of false negatives and false positives are shown in Figure 3.

**Figure 3:**
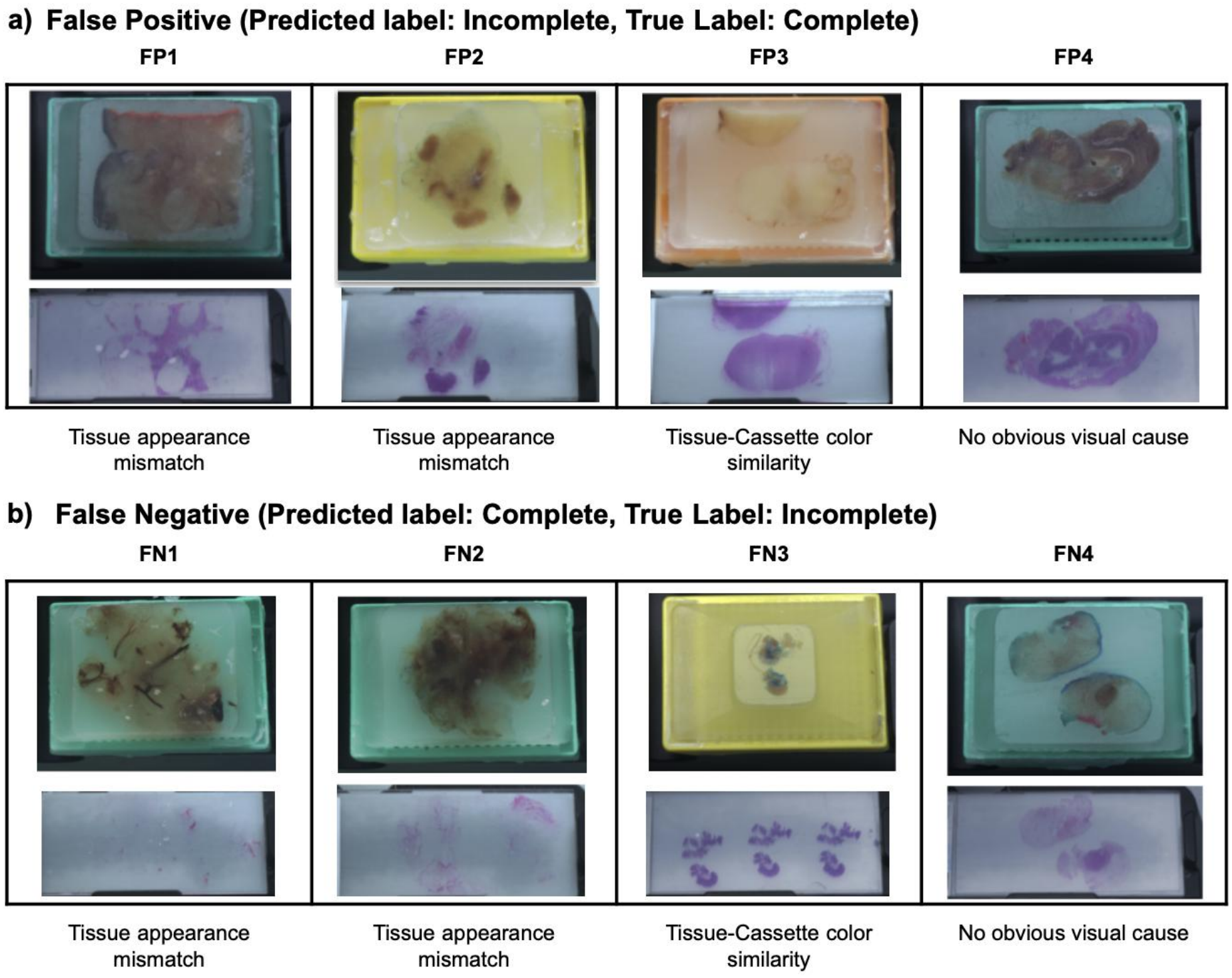
: Representative examples of model misclassifications and observed failure modes. a) False-positive cases. b) False-negative cases.

## 4. Discussion

### 4.1 Model Performance and Source of Misclassification

The proposed model demonstrated strong performance for detecting incomplete block-slide pairs, achieving a sensitivity of 0.925 and a precision of 0.864. High sensitivity is particularly important for this task as false negative predictions may result in incompletely transferred tissue remaining undetected, with the potential for diagnostically relevant tissue being absent from the slide, increasing the risk of incomplete pathological assessment^6,11^. However, precision remains an important consideration for practical deployment. Although the model successfully identified most incomplete cases, further improvement in precision would reduce unnecessary false-positive alerts and minimise additional review burden for histotechnologists.

Error analysis suggested two main modes of failure, block-slide tissue appearance mismatch and low colour contrast between the tissue and the block cassette. Tissue appearance mismatch was observed in both false-positive and false-negative cases and was frequently associated with lymphoid-related and breast specimens. Breast tissue commonly contains adipose components^18^, while lymph nodes are frequently associated with surrounding perinodal adipose tissue^19^. During tissue processing, free lipids such as fatty acids and triglycerides are extracted by organic solvents, leaving unstained spaces within adipose-rich tissue sections^20^. As a result, adipose tissue can appear prominent in the FFPE block but comparatively sparse or less visually distinct on the corresponding glass slide. Importantly, in the routine workflow, the assessment of completeness by histotechnologists is not based solely on visual similarity between the block and slide, domain knowledge regarding the diagnostic relevance of different tissue components is often incorporated. For example, a lymph node may be surrounded by adipose tissue in the block, while the diagnostically relevant component is the lymphoid tissue itself. A slide may therefore be considered complete despite incomplete transfer of the surrounding adipose tissue. In contrast, the computer vision model does not have this context and hence may interpret such differences as evidence of incomplete tissue transfer. This may partly explain the occurrence of both false-positive and false-negative predictions in specimens with block-slide appearance differences. Next, the low colour contrast observed between tissue and the surrounding cassette in some misclassified cases may have reduced the model’s ability to distinguish tissue from background, potentially contributing to erroneous completeness predictions. Notably, several misclassified pairs lacked obvious visual features that could explain the model prediction. Future work could incorporate explainability methods adapted to Siamese networks to identify the image regions contributing to completeness predictions.

These findings highlight several opportunities for further model improvement. Increasing the sample size of challenging specimens in particular adipose-rich breast and lymphoid-related tissues, could improve model robustness. Future work could also explore Vision Transformer (ViT)-based architectures, particularly medical/pathology domain-specific pretrained models such as UNI^3^, Virchow^1^, or MerMed^4^, which may provide more pathology-relevant feature representations. Patch-level representations may also enable more localised comparison between block and slide images, potentially improving the detection of missing tissue that may be overlooked when relying only on global image embeddings. Concurrently, image preprocessing or feature-extraction strategies that improve the contrast between tissue, and the cassette may help reduce errors in cases where the tissue and cassette colours are visually similar.

### 4.2 Clinical Translation and Workflow Integration

A key challenge for clinical translation is the acquisition of block and slide images without disrupting the routine histopathology workflow. While the macroscopic view of the slide images from whole-slide scanning may be used for the application, scanning introduces additional processing time and occurs relatively late in the workflow. In the present study, block and slide images were acquired manually limiting the practical efficiency gained over conventional visual inspection. Therefore, automation of image acquisition will be crucial for future implementation. Recent developments in pathology laboratory automation have demonstrated the feasibility of using robotic and collaborative robotic systems for specimen and slide handling, including transfer between staining, coverslipping, scanning, and archiving systems^21,22^. Such approaches could potentially be adapted to automate the image acquisition of block and slide, reducing manual handling and supporting integration into routine histopathology workflows.

While the present study evaluated completeness by comparing block and stained slide images, performing quality control earlier in the histopathology workflow may provide greater operational benefit. Earlier identification of incomplete tissue transfer could facilitate timely corrective action, potentially reducing unnecessary downstream processing, reagent consumption and histotechnologist workload. However, assessing completeness at different stages of tissue processing presents distinct challenges due to variation in tissue appearance and imaging conditions. Further studies could therefore investigate the feasibility and effectiveness of automated completeness assessments at different stages of the histopathology workflow.

### 4.3 Study Limitation

There are several limitations to this study. First, this study addresses only tissue completeness detection, which accounts for a part of comprehensive quality control requirements. Other critical parameters including tissue folding, staining quality and air bubble detection remain unaddressed and require separate model development.

Secondly, the ground-truth labels were derived from routine histopathology workflow decisions where incomplete block-slide pairs were collected from cases rejected by histotechnologists whereas complete pairs were those that were accepted. As discussed in an earlier section, routine assessment of completeness involves visual relevance and domain knowledge regarding the diagnostic relevance of individual tissue components. Hence, these routine workflow decisions may be subject to interrater variability, which was not formally assessed in the present study. Future studies should include independent assessment by multiple histotechnologists and measuring interrater agreement using appropriate reliability measures.

Next, the current model provides predictions only at the block-slide level. This limits both the interpretability and practical usability of the model as it does not indicate which tissue regions contributed to the predictions, making it difficult for users to interpret model outputs. Future work could explore patch-level interpretability or segmentation-based approaches to localise regions contributing to incomplete predictions and provide more informative outputs for histotechnologist review.

Lastly, the data from this study was collected from a single institution, limiting generalisability to other laboratory settings with different tissue processing protocols, imaging equipment, or case mix. In addition, the training dataset of 684 block-slide pairs comprising 72 unique types of tissue, the number of training examples available for each tissue type was relatively limited. As different tissue types exhibit distinct structural characteristics, the available data may not have been sufficient to fully capture the variability across all the tissue types. This may have contributed to the reduced performance observed in more challenging specimens, such as adipose-rich breast tissue. As such, future studies incorporating substantially larger multi-centre datasets with greater representation of individual tissue types and wider range of imaging conditions including variation in image acquisition device, illumination geometry and polarisation setting could help improve model generalisation and robustness.

## 5. Conclusion

This study presented a Siamese ConvNeXt-Based deep learning model, for automated block-slide completeness assessment in histopathology laboratory quality control. The model demonstrated high sensitivity and acceptable precision in detecting incomplete tissue transfer, while maintaining computational efficiency compatible with high-throughput laboratory workflows. Future work will focus on multi-centre validation, improving robustness to challenging tissue characteristics and image acquisition conditions, and evaluating the system against routine histotechnologist assessment as part of its integration into the histopathology workflow.

## Data Availability

Due to institutional data governance policies and patient confidentiality requirements, the image data are not publicly available.

## Author’s Contribution

Problem Conceptualization: CCL^2^, JI^2^, JYT^2^, LYK^2^, YL^1^

Data Collection & Methodology: YL^1^, LYC^1^, DJJC^1^, JYT^2^, LSHL^1^

Investigation: DJJC^1^, JYT^2^, LSHL^1^, SWS^2^

Data curation: DJJC^1^, JYT^2^, LSHL^1^, SWS^2^

Formal analysis: YL^1^, LYC^1^, DJJC^1^, LSHL^1^, LYC^1^, SWS^2^

Software: YL^1^, LYC^1^, DJJC^1^, LSHL^1^

Resources: YL^1^, LYC^1^, CC^2^, HMC^2^, LHS^2^, SYH^2^

Project administration: YL^1^, CC^2^, HMC^2^, LHS^2^, SYH^2^,

Data Collection Supervision: CCL^2^, JI^2^, YL^1^, LYK^2^

Writing – original draft: JI^2^, LHS^2^, SWS^2^, YL^1^, DJJC^1^, LSHL^1^

Writing – review & editing: All authors

## Acknowledgements

This work was supported by Ngee Ann Polytechnic through the 10th NP Decentralised GAP Fund (DGF), March 2024, under Grant No. NPO_23GAP001.The authors would like to thank Ms Lee Wan Rong for assistance with data collection. The authors also gratefully acknowledge Techfox for sponsoring and facilitating in this project.

