## Supplemental Figure 1 for "AI Driven Quality Control: Siamese ConvNeXt-Based Deep Learning Model for Block-Slide Tissue Section Completeness in Histopathology"

### Contents

- Supplementary Note 1: Comparison of feature extraction backbone
- Supplementary Figure 1: Comparison of model performance between evaluated feature extraction backbone
- Supplementary Table 1: Breakdown of tissue type of misclassified cases

### Supplementary Notes

### Comparison of Feature Extraction Backbone

Model performance was compared on the validation dataset using threshold-independent metrics. The evaluated feature extraction backbones included VGG16, ResNet50, EfficientNet-V2-S, and ConvNeXt-Tiny. Among these, ConvNeXt-Tiny achieved the highest ROC-AUC (0.979, 95% CI: 0.952 - 0.996 ) and PR-AUC (0.988, 95% CI : 0.972 - 0.998 ) (**Figure S1**) and was therefore selected as the feature extraction backbone for the final model.

### Supplementary Figure

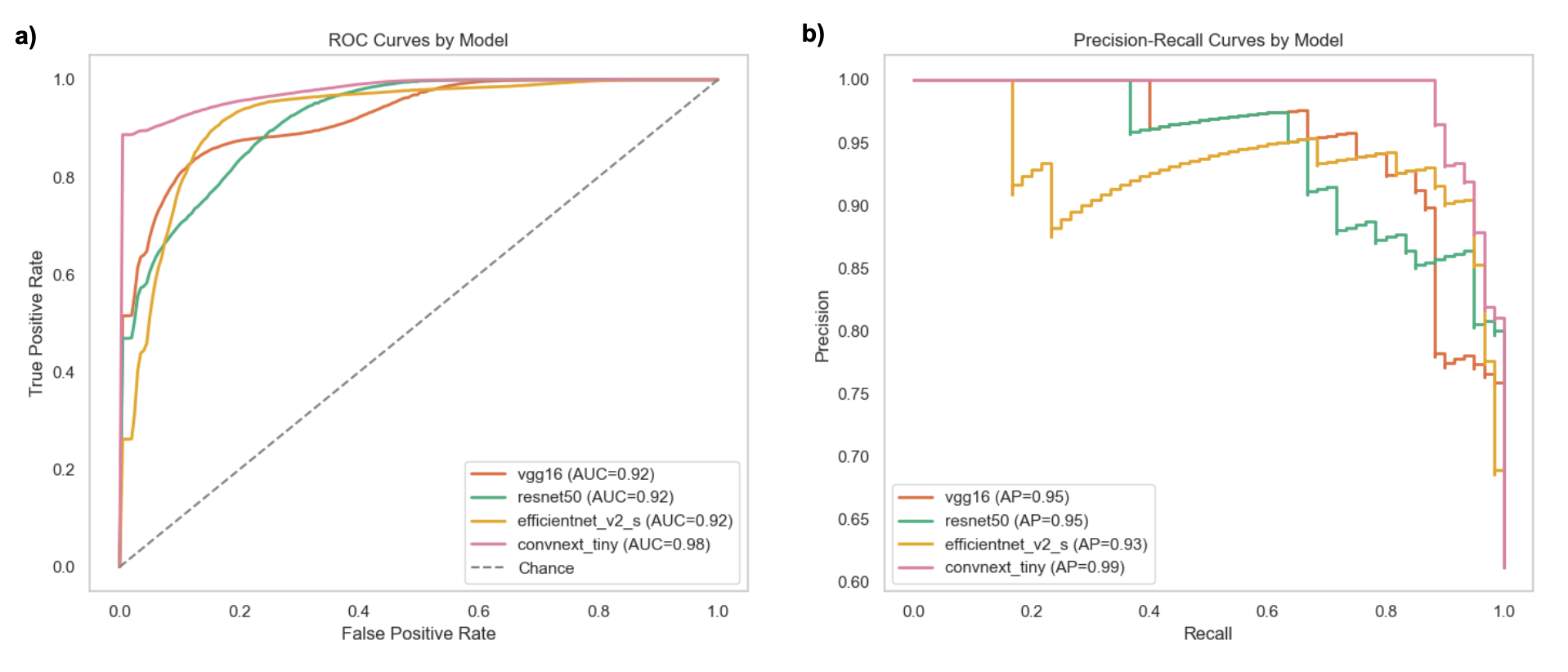

Figure S1: Comparison of model performance between evaluated feature extraction backbone. **a)** ROC-AUC **b)** PR-AUC curves

### Supplementary Table

Table S1: Breakdown of tissue type of misclassified cases

| Tissue Type | Total Misclassified | False Positive | False Negative |
| --- | --- | --- | --- |
| Breast | 4 | 2 | 2 |
| Colon | 4 | 2 | 2 |
| Lymph | 4 | 4 | - |
| Lymph Node | 3 | 3 | - |
| Skin | 3 | 2 | 1 |
| Rectal | 3 | 1 | 2 |
| Sentinel Lymph Node | 2 | 2 | - |
| Gall Bladder | 2 | 2 | - |
| Lung | 1 | - | 1 |
| Abdominal Wall | 1 | - | 1 |
